# Plasma miRNAs Biomarkers of CNR1 Occupancy by CB1 Receptor Orthosteric Agonists and a Positive Allosteric Modulator in Mice

**DOI:** 10.64898/2026.12.18.775333

**Authors:** Shamika A. Bhikule, Mohammed A. Mustafa, Deepa Upreti, Zhixing Wu, Feng Tao, Ruth A. Ross, Dana E. Selley, Dai Lu, Aron H. Lichtman, Rajesh C. Miranda

## Abstract

Circulating plasma microRNAs (miRNAs) serve as sensitive, minimally invasive pharmacodynamic biomarkers for multiple drug classes, integrating systemic gene regulatory responses into an accessible peripheral readout. However, the extent to which ligand class-specific engagement of the cannabinoid-1 (CB1) receptor, which is widely expressed in brain and in peripheral tissues, produces distinct, receptor-dependent plasma miRNA signatures remains unstudied.

Here we examined plasma miRNA profiles of the low efficacy orthosteric agonist/phytocannabinoid Δ^9^-tetrahydrocannabinol (THC), the high efficacy orthosteric agonist/synthetic cannabinoid CP55,940, and the CB1 positive allosteric modulator/allosteric agonist ZCZ011 in CB1 wild-type (+/+) and knockout (-/-) mice to determine whether ligand class-specific CB1 engagement results in distinct circulating miRNA signatures.

Differential expression analysis revealed that THC, CP55,940, and ZCZ011 produced unique CB1-dependent plasma miRNA signatures in wild-type mice. Strikingly, these ligand-dependent signatures were absent in CB1 (-/-) mice, suggesting CB1 receptor dependence. Across all three ligands, no differentially expressed miRNAs were shared between CB1 (+/+) and (-/-) mice, supporting CB1-dependent regulation of miRNAs identified in wild-type animals. CB1-dependent miRNA signatures were largely ligand dependent, with minimal overlap among ligands, distinct patterns of up and downregulation, and distinct predicted pathway enrichment profiles consistent with ligand-specific CB1 signaling. Receiver operating characteristic (ROC) analysis showed moderate to excellent discriminatory performance of individual CB1-dependent miRNAs. Notably, let-7c-5p was the only shared CB1-dependent miRNA signature between THC and CP55,940 with acceptable ROC discrimination.

Together, these findings demonstrate that plasma miRNAs provide ligand class-selective CB1 receptor-dependent pharmacodynamic signatures, highlighting their potential as non-invasive biomarkers for monitoring cannabinoid receptor engagement.

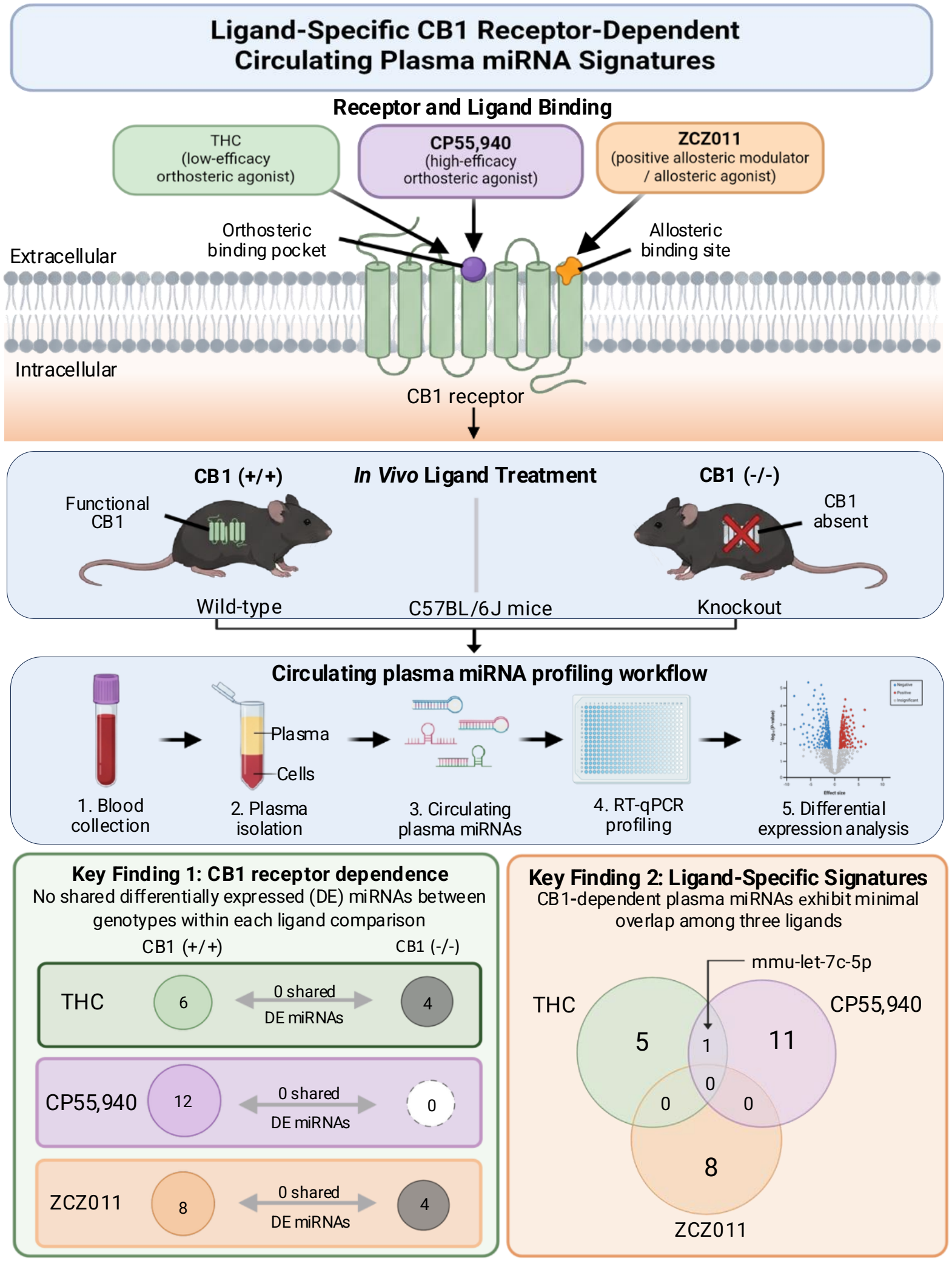

**Significance statement:** A major gap in cannabinoid pharmacology and drug development is the lack of non-invasive biomarkers capable of distinguishing ligand-specific cannabinoid CB1 receptor responses. The present study demonstrates the unique receptor-dependent circulating miRNA signatures in mice by pharmacologically distinct CB1 ligands, thus providing proof of principle for the development of non-invasive pharmacodynamic biomarkers to characterize the molecular consequences of CB1 receptor modulation.

## INTRODUCTION

The cannabinoid type 1 receptor (CB1) is the most abundantly expressed G-protein-coupled receptor in the mammalian central nervous system and is also expressed at substantial levels in peripheral tissues including liver, adipose tissue, kidney, gastrointestinal tract, immune cells, and others [1–3]. CB1 serves as a major mediator of endocannabinoid signaling, which regulates neurotransmitter release, synaptic plasticity, pain processing, stress responses, reward motivated behavior, appetite, mood, and peripheral immune function through G_αi/o_-mediated inhibition of adenylyl cyclase, modulation of ion channels, and β-arrestin-dependent signaling pathways [2, 4, 5]. Due to its wide-ranging physiological roles, CB1 represents a promising pharmacological target for managing diverse health conditions [1, 2, 6]. CB1 ligands bind to the orthosteric (i.e., primary binding) site, where endocannabinoids bind, and to allosteric sites, which modulate CB1 activity. Orthosteric ligands include low efficacy agonists (e.g. tetrahydrocannabinol, Δ9-THC), which produce submaximal G_αi/o_ activation, high efficacy agonists (e.g., CP55,940), which elicit increased receptor activity, and antagonists/inverse agonists (e.g., rimonabant), which can decrease G_i_/G_o_ activation as well as functionally serve as receptor antagonists[7]. Allosteric modulators bind to topographically distinct allosteric sites to either potentiate (i.e., positive allosteric modulators (PAMs) and allosteric agonists) or reduce (i.e., negative allosteric modulators; NAMs) endogenous cannabinoid tone without directly occupying the orthosteric pocket [8, 9].

CB1 orthosteric ligands display biased signaling which includes β-arrestin recruitment and/or adenylyl cyclase inhibition, ion channel modulation, receptor internalization, and ERK1/2 phosphorylation [10, 11]. In contrast, CB1 allosteric ligands bind at sites distinct from the orthosteric pocket. ZCZ011 was initially characterized as CB1 PAM/ago-PAM, though a subsequent study indicate that it is primarily an allosteric agonist whose PAM activity is limited and ligand-dependent. [8, 12]. The mechanistic distinctions in intrinsic efficacy, signaling arm preferences, and binding site topology among CB1 ligands are predicted to generate distinct downstream transcriptional and gene regulatory responses, as each ligand class stabilizes different conformational states of CB1 receptor coupled to different intracellular effectors [11, 13, 14]. Even though these differences are important for pharmacodynamics and potential therapeutic development, the *in vivo* molecular signatures of CB1 ligands remain poorly characterized, representing a significant gap in our knowledge.

Despite extensive investigation of CB1 receptor pharmacology, no validated non-invasive *in vivo* biomarker currently exists that can distinguish the molecular signature profiles of different CB1-targeting ligands. This represents an important translational gap in understanding the biological consequences of targeting CB1 with low and high efficacy orthosteric agonists, as well as allosteric modulators. Common methodologies for evaluating CB1 receptor *in vivo* engagement predominantly utilize behavioral endpoints, including the cannabinoid behavioral tetrad [15, 16] and the drug discrimination assay [17, 18], as well as *ex vivo* receptor binding assays, autoradiography, or positron emission tomography with radiolabeled cannabinoid tracers [19–22]. Although these approaches provide reproducible pharmacological readouts, they remain limited by their indirect nature, inability to resolve ligand class-specific signaling, technical complexity, and limited applicability for routine pharmacodynamic monitoring in preclinical and clinical settings. Moreover, these approaches do not readily resolve qualitative differences between CB1 orthosteric agonists, phytocannabinoids and PAMs/allosteric agonists [2].

Circulating microRNAs (_Circ_miRNA) are small non-coding RNAs of approximately 18–22 nucleotides that are detectable in plasma and other biofluids in a remarkably stable form, protected from degradation by encapsulation within extracellular vesicles or association with RNA-binding proteins, and have emerged as accessible molecular readouts of systemic gene regulatory activity [23, 24]. Moreover, _Circ_miRNA profiles are sensitive to pharmacological perturbation and have demonstrated utility as pharmacodynamic biomarkers of drug efficacy, toxicity and receptor mediated pharmacodynamic responses [25–27]. THC administration in mouse and nonhuman primate models has been demonstrated to alter miRNA expression *in vivo* [28–30]. In mice, THC induced changes in intracellular miRNA expression in immune-cell populations, linked to inflammatory and myeloid-cell regulatory responses [29, 30] and in SIV-infected rhesus macaques, chronic THC administration altered miRNA expression in intestinal tissue [28]. A more recent study documented THC-associated changes in the abundance and compartmentalization of extracellular miRNAs in blood plasma extracellular vesicles and extracellular condensates in the context of antiretroviral therapy [31]. Together, these studies support the potential of _Circ_miRNAs as pharmacodynamic readouts of cannabinoid exposure. However, whether the downstream molecular consequences of CB1 receptor engagement by pharmacologically distinct ligands are reflected in circulating plasma miRNA expression profiles, as well as whether such profiles can discriminate among ligands has not been systematically investigated.

Thus, the present study tested the hypothesis that *in vivo* administration of CB1 orthosteric agonists would elicit a shared CB1-dependent circulating plasma miRNA signature that would differ from that elicited by allosteric agonist modulators. Accordingly, we compared plasma miRNA expression profiles following administration of the low efficacy CB1 orthosteric agonist THC, the high efficacy CB1 orthosteric agonist CP55,940, and the CB1 PAM/allosteric agonist ZCZ011. To determine CB1 receptor-dependent miRNA, we evaluated each ligand in CB1 knockout (-/-) mice versus wild-type (+/+) mice.

## METHODS

### Animals

Subjects consisted of male and female CB1 germline (-/-) and (+/+) mice derived from CB1 heterozygous (+/-) breeding pairs originally obtained from the National Institute of Mental Health [32], and then backcrossed onto a C57BL/6J background for at least 15 generations in the VCU Mutant Mouse Core (Richmond, Virginia), as previously reported [33]. Mice were weaned at 21-28 days of age, and genotyped via tail-snip tissue (Transetyx, Inc., Cordova, TN). Based on genotyping analysis, CB1 (-/-) mice were 90% similar to C57BL/6J, 6% similar to C57BL/6N, and 4% similar to 129/Sv mice. Animals were housed and maintained in the AAALAC-approved vivarium at Virginia Commonwealth University (Richmond, VA). Animals were provided with water and Teklad LM-485 Mouse Diet (7012; Envigo/Teklad Diets, Madison, WI) *ad libitum* with a 12-hour light/dark cycle beginning at 0600. Animal studies were conducted in compliance with the National Institutes of Health Guide for the Care and Use of Laboratory Animals and approved by the VCU Institutional Animal Care and Use Committee (Protocol # AD10000369).

### Drugs and treatment paradigm

Δ^9^-tetrahydrocannabinol (THC; 10 mg/kg), CP55,940 (0.3 mg/kg), and ZCZ011 (40 mg/kg) were dissolved in a vehicle consisting of dimethyl sulfoxide (DMSO; J.T. Baker, Phillipsburg, NJ), ethanol (200-proof) (Koptec, King of Prussia, PA), Kolliphor EL (Sigma-Alrich, Steinheim, Germany), and saline (0.9%) (RICCA Chemical Company, Arlington, TX), in a ratio of 20% DMSO and 80% 1:1:8 ethanol:Kolliphor EL:saline. These doses of THC and CP55,940 elicit cannabimimetic effects as assessed in the tetrad [16] and drug discrimination assays [34, 35], while this dose of ZCZ011 produces antinociceptive effects in the chronic constriction of sciatic nerve model of neuropathic pain but is devoid of cannabimimetic pharmacological effects in tetrad and drug discrimination assays[8]. THC and CP55,940 were supplied by the National Institute on Drug Abuse (NIDA; Rockville, MD). ZCZ011 were synthesized at the Irma Lerma Rangel School of Pharmacy at Texas A&M University (Kingsville, TX) according to previously published protocols. Beginning at 8-28 weeks of age, each subject received a subcutaneous injection of drug or vehicle in a volume of 1mL/ 100g of body weight once a day for three days of either vehicle or drug.

### Plasma collection and processing

Mice were euthanized via rapid decapitation at 48 h following the final injection, and blood was collected from the brachiocephalic trunk into a collection tube containing a dipotassium ethylenediaminetetraacetic acid (K2EDTA) anticoagulant. The tube was gently inverted 8-10 times before fractionation by centrifugation at a maximum relative centrifugal force of 1800 for 15 min. Immediately following centrifugation, the top/plasma layer was collected via pipette and placed into labeled aliquot tubes. Plasma samples were stored at -80°C and shipped overnight on dry ice to Texas A&M University (Bryan, TX) for RNA extraction and qPCR assessment.

### Sample purity / Quality Control assessment

Plasma samples can be hemolyzed and contaminated with miRNAs from lysed erythrocytes, which we monitored by implementing three quality control measures consistent with methods previously established in our laboratory [36–38]. <u>Quality Control Assessment I</u>: Plasma sample quality was evaluated prior to RNA extraction using a NanoDrop spectrophotometer (NanoDrop 2000, Thermo Fisher Scientific) by measuring absorbance at 414 nm to assess hemolysis [Salem et al., 2020]. Elevated absorbance reflects the presence of free hemoglobin from erythrocyte lysis. Samples with absorbance values >0.30 were classified as hemolyzed. <u>Quality Control Assessment II</u>: Erythrocyte contamination was further assessed by measuring mRNA expression of the erythrocyte-specific band-3 membrane protein (SLC4A1) through quantitative RT-PCR [Salem et al., 2020]. cDNA was synthesized with the qScript cDNA Synthesis Kit (Quantabio, Beverly, MA). PCR was performed using PerfeCTa SYBR Green FastMix (Quantabio, Beverly, MA) and specific primers (forward: 5′-aacgagtgggaacgtagctg-3′; reverse: 5′-cttcatattcctcctgctccag-3′) on the Applied Biosystems ViiA™ 7 Real-Time PCR System. Positive SLC4A1 amplification indicated erythrocyte contamination. <u>Quality Control Assessment III</u>: Each sample was further assessed by comparing the relative expression of erythrocyte-enriched miR-451a to miR-23a-3p[36, 37]. Samples with relative expression ratios exceeding 5.59 were classified as hemolyzed. This assessment was the primary criterion for exclusion, resulting in the exclusion of one sample from the study.

### RNA Extraction

Total RNA was extracted from the available volume of plasma samples using the miRNeasy Mini RNA Isolation Kit (Qiagen, Gaithersburg, MD), following the manufacturer’s instructions. MS2 carrier RNA (1.5 µL per sample) was added during extraction to maximize RNA yield and recovery from small amounts or low-concentration samples[37]. RNA concentration was measured with a NanoDrop spectrophotometer (NanoDrop 2000, Thermo Fisher Scientific), and RNA samples were stored at −80 °C.

### MicroRNA Profiling

cDNA was synthesized using total RNA at a concentration of 5 ng/µL with the miRCURY LNA Universal RT cDNA synthesis kit (Exiqon/Qiagen). cel-miR-39-3p and UniSp6 RNA were added as internal spike-in controls, following the miRCURY LNA RNA Spike-in Kit instructions. MiRNA profiles were measured with the mouse MiRCURY LNA miRNA Panel (Exiqon/Qiagen Catalog #: 339325, Version/ID: YAMM-206ZE-2), which included 88 validated miRNA targets. Quantitative PCR was performed using the Applied Biosystems ViiA™ 7.

### Data Analysis

Cycle thresholds were calculated for each expressed miRNA. The highest detected Ct value across all samples was identified, and undetermined values, i.e., those below the limit of detection were assigned a Ct value one cycle higher than the highest detected Ct (highest Ct + 1). miRNAs detected in fewer than 80% of samples within each group were excluded from further analysis. Differential expression analysis was conducted separately within (+/+) and (-/-) groups using independent-samples t-tests for each treatment group. Bootstrap resampling with replacement was used to generate robust confidence intervals, and effect sizes were calculated using IBM SPSS Statistics (version 29.0.2.0)[36, 37]. Given the small sample sizes inherent to this study design, a liberal Benjamini and Hochberg False Discovery Rate (FDR)-corrected threshold of α=0.2 was adopted in conjunction with a Cohen’s d effect size > 0.4 and a bootstrapped bias-corrected accelerated (BCa) 95% confidence interval which did not cross ‘0’ was used as the third criterion to identify differentially expressed miRNAs. Volcano plots were generated in R (version 4.2.3) using the *ggplot2* package (v4.0.3 https://ggplot2.tidyverse.org/), with miRNAs plotted according to Cohen’s d effect size on the x-axis and statistical significance on the y-axis; significance thresholds of FDR-corrected p < 0.2 and |Cohen’s d| > 0.4 were overlaid to demarcate the predefined criteria for differential expression. Receiver operating characteristic (ROC) curve analysis was performed on significantly expressed miRNAs within the wild-type group using IBM SPSS Statistics (version 29.0.2.0) to evaluate the diagnostic performance of differentially expressed miRNAs. Area under the curve (AUC), sensitivity, and specificity were calculated, with AUC values interpreted as follows: 0.5 indicating no discrimination, 0.6-–0.7 poor discrimination, 0.7–0.8 acceptable discrimination, 0.8-–0.9 good discrimination, and >0.9 excellent discrimination; sensitivity and specificity values ≥70-–80% were considered indicative of acceptable diagnostic performance. Pathway enrichment analysis was performed using DIANA-miRPath v3 [39], with Kyoto Encyclopedia of Genes and Genomes (KEGG) pathway annotation and microT-CDS target prediction. A pathway union approach was used, and false discovery rate (FDR) correction was applied to significantly expressed miRNAs in wild-type samples for each treatment group.

## RESULTS

### Sample Characterization

A total of 96 plasma samples from mice of both sexes were collected across the three ligands (n = 32 per group). Following quality control assessment, 90 samples met the inclusion criteria for downstream analysis. In the THC (low efficacy CB1 orthosteric agonist) group, 29 of 32 samples were retained after excluding two due to insufficient sample availability and one that failed quality control for hemolysis. Similarly, in the CP55940 (high efficacy CB1 orthosteric agonist) group, 30 of 32 samples were retained after excluding two samples, and in the ZCZ011 (CB1 PAM) group, 31 of 32 samples were included, with one sample excluded. Hemolysis assessment using UV-Vis absorbance at 414 nm, Band-3 detection, and ΔCT (miR-23a-3p − miR-451a) confirmed acceptable plasma integrity among included samples. RNA concentration and extraction quality were within acceptable ranges across all retained samples.

### miRNA selection

miRNAs were selected from the 88-miRNA mouse panel, and only those detected in at least 80% of samples within each ligand group were included in downstream analyses. Based on this criterion, 5 of 88 miRNAs were excluded from the THC group, 8 of 88 miRNAs were excluded from the CP55940 group, and 4 of 88 miRNAs were excluded from the ZCZ011 group due to low detection frequency.

### CB1 genotype-dependent plasma miRNA responses to THC, CP55,940, and ZCZ011

Baseline comparability of vehicle control groups was confirmed by MANOVA. Neither sex (F = 0.128, p = 0.992), genotype (F = 11.885, p = 0.227), nor their interaction (F = 4.407, p = 0.364) significantly affected the multivariate miRNA profile, confirming that pre-existing sex- or genotype-related differences did not confound treatment effect analyses. The absence of differences among the vehicle control groups also suggests that uncontrolled environmental factors did not significantly influence the _circ_miRNA expression profiles. Instead, the data show that CB1 receptor activation elicits distinct plasma miRNA expression profiles in a receptor-dependent manner. Differential expression analysis was conducted separately in CB1 (+/+) and (-/-) genotypes for each ligand: THC, CP55940, and ZCZ011, using pre-defined criteria (FDR-corrected p < 0.2, Cohen’s d > 0.4, and bootstrapped BCa 95% CI excluding zero). Briefly, in CB1 (+/+) mice, significantly differentially expressed miRNAs included six for THC, 12 for CP55940, and eight for ZCZ011 (Tables 1-–3, Supplemental Table S1-S3). In CB1 (-/-) mice, THC and ZCZ011 each regulated four miRNAs, while CP55940 regulated none, representing the most pronounced genotypic dissociation among the ligands. As indicated by the baseline analysis described above, the lack of overlap in differentially expressed miRNAs between CB1 (+/+) and CB1 (-/-) mice for each ligand indicates the presence of distinct CB1-dependent miRNA signatures.

As shown in Table 1, THC led to significant differential expression in six miRNAs from CB1 (+/+) mice but not in CB1 (-/-) mice, suggesting CB1 receptor dependence. However, four distinct miRNAs were significantly regulated by THC in CB1 (-/-) mice. Interestingly these miRNAs were not significantly altered by THC in CB1 (+/+) mice, representing an effect that occurred in CB1 (-/-) mice, only (supplemental Table 1). Volcano plot analysis showed the genotype-dependent dissociation of THC-induced miRNA expression (Fig. 1). CP55940 exposure resulted in twelve differentially expressed miRNAs in CB1 (+/+) mice that were absent in CP55,940-treated CB1 (-/-) mice and vehicle-treated CB1 (+/+) mice (Table 2), indicating CB1 receptor specificity. Two miRNAs (mmu-miR-106a-5p and mmu-miR-93-5p) were particularly noteworthy. Both exhibited increased ligand-dependent expression in CB1 (+/+) mice but exhibited decreased ligand-dependent expression in KO animals (albeit exceeding only 2 out of 3 criteria for significance in CB1 (-/-) mice). Volcano plot analysis confirmed the lack of CP55,940-induced of these miRNAs (Fig. 2). Finally, ZCZ011 led to decreased levels of seven miRNAs and the increase of one miRNA in CB1 (+/+) mice that did not occur in CB1 (-/-) mice (Table 3), again demonstrating a CB1 receptor-dependent effect. In CB1-KO mice, 4 miRNAs were significantly regulated by the ligand. However, none of these overlapped with the miRNAs that were significantly regulated in wild-type CB1 (+/+) mice, confirming the CB1 receptor dependence of the ZCZ011 (PAM)-induced miRNA expression (Fig. 3). Collectively, each ligand produced distinct changes in miRNA expression in CB1−/− mice that did not overlap with those observed in CB1(+/+) mice, highlighting the profound influence of CB1 receptor expression on circulating miRNA profiles.

**Figure 1.**
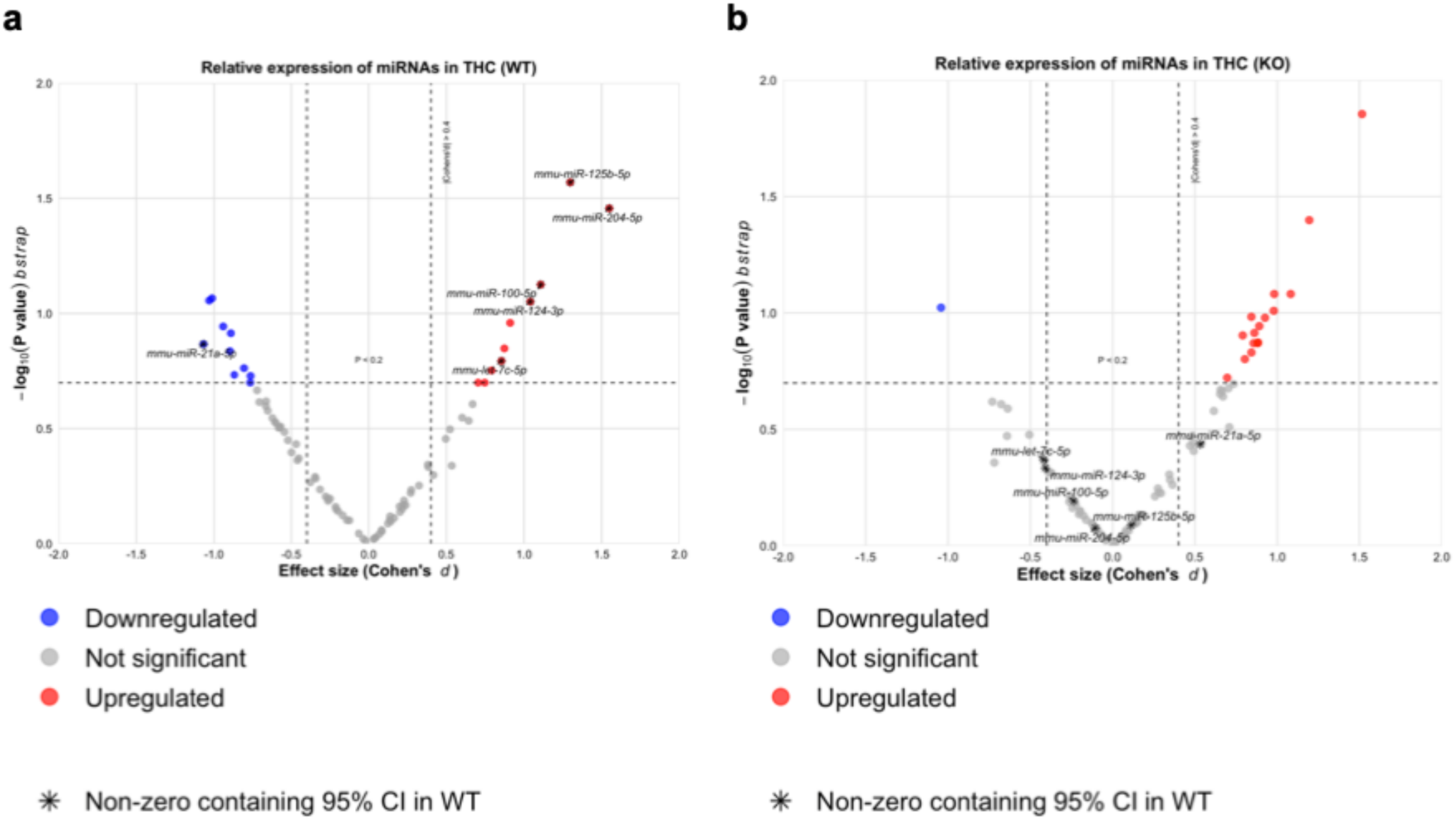
Volcano plot of THC-induced plasma miRNA expression changes in CB1 wild-type and knockout mice. Volcano plots show miRNA expression responses to THC treatment in (a) CB1 wild-type (+/+) and (b) CB1 knockout (-/-) mice each compared with their respective vehicle-treated controls. Effect size (Cohen’s *d*) is plotted on the x-axis and −log10 bootstrap *p*-value on the y-axis. Vertical dashed lines indicate the effect-size threshold (|*d*| > 0.4), and the horizontal dashed line indicates the statistical threshold (*p* < 0.2). Upregulated miRNAs are shown in red, downregulated miRNAs in blue, and miRNAs not meeting the significance criteria in gray. Significance was defined by bootstrap *p* < 0.2, Cohen’s |*d*| > 0.4, and non-zero containing 95% CI in WT. miRNAs labeled with an asterisk (*) represent statistically significant miRNAs in wild-type mice and are also marked in the CB1 knockout group for comparison.

**Figure 2.**
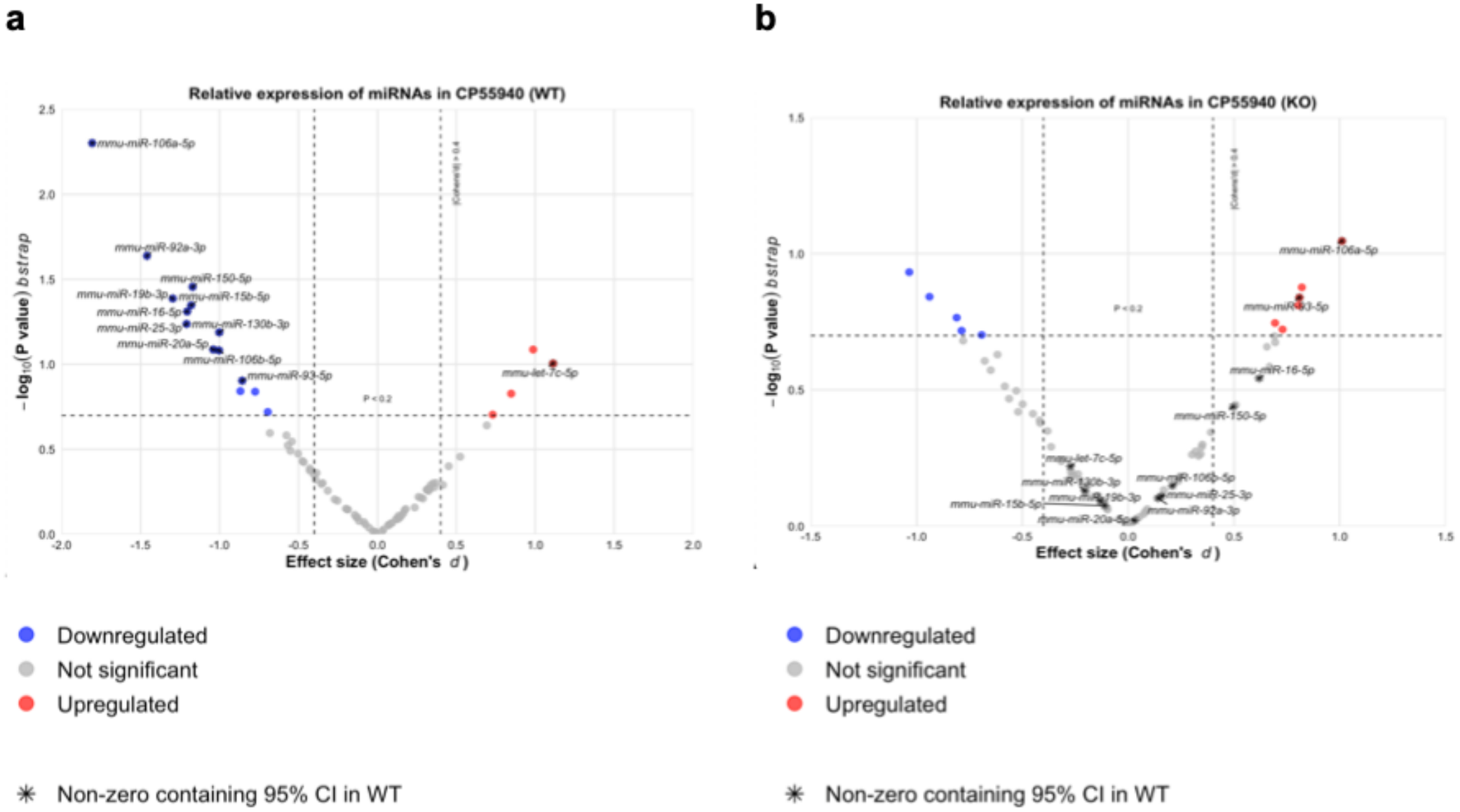
Volcano plot of CP55,940-induced plasma miRNA expression changes in CB1 wild-type and knockout mice. Volcano plots show miRNA expression responses to CP55,940 treatment in (a) CB1 wild-type (+/+) and (b) CB1 knockout (-/-) mice each compared with their respective vehicle-treated controls. Effect size (Cohen’s *d*) is plotted on the x-axis and −log10 bootstrap *p*-value on the y-axis. Vertical dashed lines indicate the effect-size threshold (|*d*| > 0.4), and the horizontal dashed line indicates the statistical threshold (*p* < 0.2). Upregulated miRNAs are shown in red, downregulated miRNAs in blue, and miRNAs not meeting the significance criteria in gray. Significance was defined by bootstrap *p* < 0.2, Cohen’s |*d*| > 0.4, and Non-zero containing 95% CI in WT. miRNAs labeled with an asterisk (*) represent statistically significant miRNAs in wild-type mice and are also marked in the CB1 knockout group for comparison. Note that mmu-miR-106a-5p and mmu-miR-93-5p met two of three significance criteria in CB1-KO mice (p < 0.2 and |Cohen’s d| > 0.4) but exhibited directional reversal relative to WT (downregulated in WT, upregulated in KO) and confidence intervals crossing zero, precluding CB1-dependent classification.

**Figure 3.**
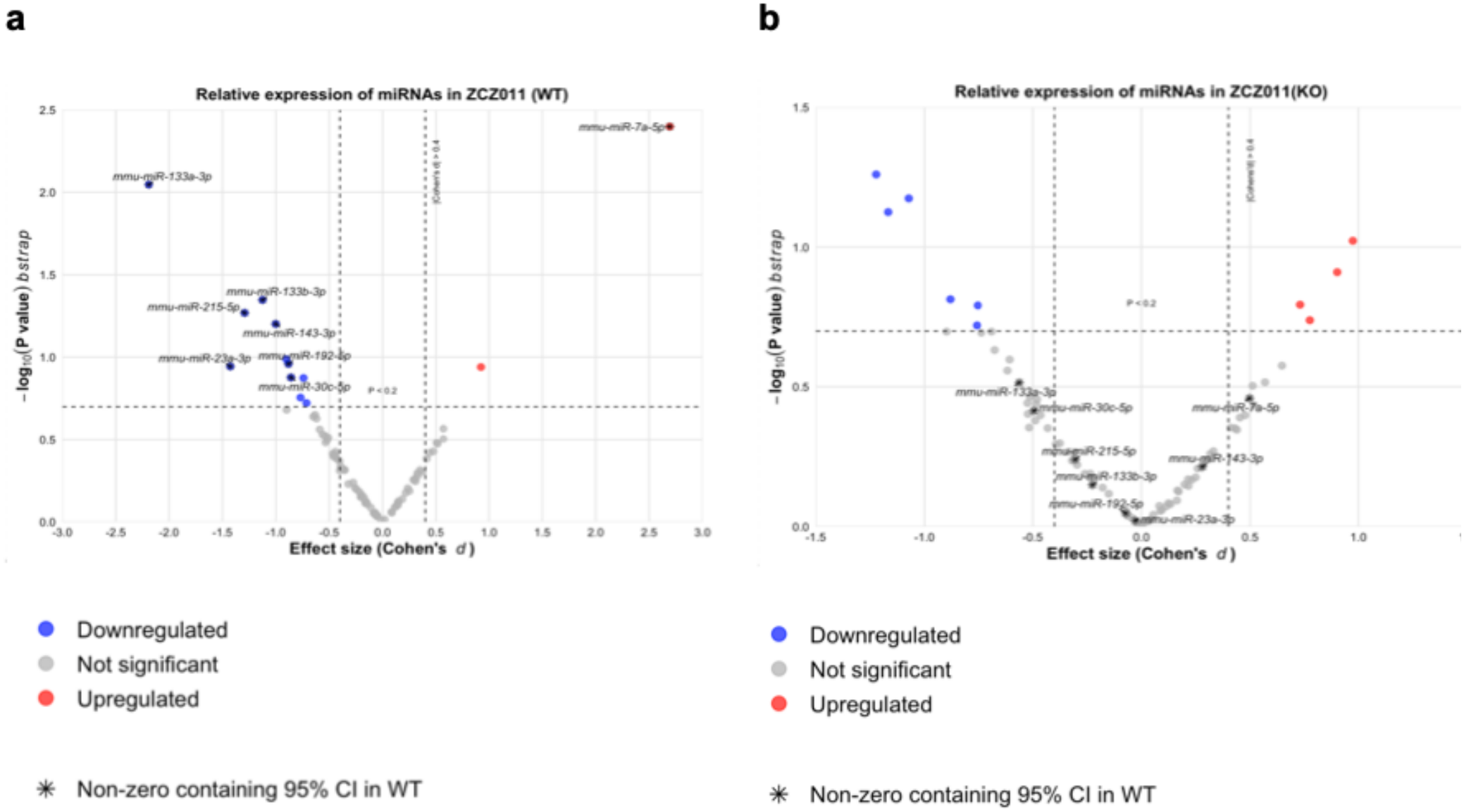
Volcano plot of ZCZ011-induced plasma miRNA expression changes in CB1 wild-type and knockout mice. Volcano plots show miRNA expression responses to ZCZ011 treatment in (a) CB1 wild-type (+/+) and (b) CB1 knockout (-/-) mice each compared with their respective vehicle-treated controls. Effect size (Cohen’s *d*) is plotted on the x-axis and −log10 bootstrap *p*-value on the y-axis. Vertical dashed lines indicate the effect-size threshold (|*d*| > 0.4), and the horizontal dashed line indicates the statistical threshold (*p* < 0.2). Upregulated miRNAs are shown in red, downregulated miRNAs in blue, and miRNAs not meeting the significance criteria in gray. Significance was defined by bootstrap *p* < 0.2, Cohen’s |*d*| > 0.4, and Non-zero containing 95% CI in WT. miRNAs labeled with an asterisk (*) represent statistically significant miRNAs in wild-type mice and are also marked in the CB1 knockout group for comparison.

**Table 1.** Significant CB1-dependent plasma miRNA expression signatures following THC (Low Efficacy Agonist) treatment.

| **miRNA** | **Direction** | **WT Significant** | **KO Significant** | **WT Cohen's d** |
|---|---|---|---|---|
| mmu-miR-204-5p | Upregulated | **YES** | **NO** | 1.5483 |
| mmu-miR-125b-5p | Upregulated | **YES** | **NO** | 1.2967 |
| mmu-miR-100-5p | Upregulated | **YES** | **NO** | 1.1073 |
| mmu-miR-21a-5p | Downregulated | **YES** | **NO** | -1.0675 |
| mmu-miR-124-3p | Upregulated | **YES** | **NO** | 1.0406 |
| mmu-let-7c-5p | Upregulated | **YES** | **NO** | 0.8547 |

Note: miRNAs are ordered by absolute Cohen's d effect size from largest to smallest within each directionality group. Significance criteria; p < 0.2, Cohen's d > 0.4, and 95% bias-corrected and accelerated bootstrap confidence interval excluding zero. YES indicates that all three significance criteria were met; NO indicates that significance criteria were not met. Effect size color coding: dark green = very large effect (|d| > 1.3); medium green = large effect (|d| 0.9–1.3); light green = moderate effect (|d| 0.4–0.9).

**Table 2.** Significant CB1-dependent plasma miRNA expression signatures following CP55940 (High Efficacy Agonist) treatment.

| **miRNA** | **Direction** | **WT Significant** | **KO Significant** | **WT Cohen's d** |
|---|---|---|---|---|
| mmu-miR-106a-5p | Downregulated | **YES** | **NO** | -1.806357 |
| mmu-miR-92a-3p | Downregulated | **YES** | **NO** | -1.459235 |
| mmu-miR-19b-3p | Downregulated | **YES** | **NO** | -1.295642 |
| mmu-miR-25-3p | Downregulated | **YES** | **NO** | -1.207794 |
| mmu-miR-16-5p | Downregulated | **YES** | **NO** | -1.204562 |
| mmu-miR-15b-5p | Downregulated | **YES** | **NO** | -1.178908 |
| mmu-miR-150-5p | Downregulated | **YES** | **NO** | -1.169975 |
| mmu-let-7c-5p | Upregulated | **YES** | **NO** | 1.113556 |
| mmu-miR-20a-5p | Downregulated | **YES** | **NO** | -1.039038 |
| mmu-miR-106b-5p | Downregulated | **YES** | **NO** | -1.003071 |
| mmu-miR-130b-3p | Downregulated | **YES** | **NO** | -1.001055 |
| mmu-miR-93-5p | Downregulated | **YES** | **NO** | -0.856088 |

Note: miRNAs are ordered by absolute Cohen's d effect size from largest to smallest within each directionality group. Significance criteria; p < 0.2, Cohen's d > 0.4, and 95% bias-corrected and accelerated bootstrap confidence interval excluding zero. YES indicates that all three significance criteria were met; NO indicates that significance criteria were not met. Effect size color coding: dark green = very large effect (|d| > 1.3); medium green = large effect (|d| 0.9–1.3); light green = moderate effect (|d| 0.4–0.9).

**Table 3.** Significant CB1-dependent plasma miRNA expression signatures following ZCZ011 (Positive Allosteric Modulator/Allosteric agonist) treatment.

| **miRNA** | **Direction** | **WT Significant** | **KO Significant** | **WT Cohen's d** |
|---|---|---|---|---|
| mmu-miR-7a-5p | Upregulated | **YES** | **NO** | 2.693 |
| mmu-miR-133a-3p | Downregulated | **YES** | **NO** | -2.1904 |
| mmu-miR-23a-3p | Downregulated | **YES** | **NO** | -1.4256 |
| mmu-miR-215-5p | Downregulated | **YES** | **NO** | -1.2917 |
| mmu-miR-133b-3p | Downregulated | **YES** | **NO** | -1.1242 |
| mmu-miR-143-3p | Downregulated | **YES** | **NO** | -1.0007 |
| mmu-miR-192-5p | Downregulated | **YES** | **NO** | -0.8811 |
| mmu-miR-30c-5p | Downregulated | **YES** | **NO** | -0.8577 |

Note: miRNAs are ordered by absolute Cohen's d effect size from largest to smallest within each directionality group. Significance criteria; p < 0.2, Cohen's d > 0.4, and 95% bias-corrected and accelerated bootstrap confidence interval excluding zero. YES indicates that all three significance criteria were met; NO indicates that significance criteria were not met. Effect size color coding: dark green = very large effect (|d| > 1.3); medium green = large effect (|d| 0.9–1.3); light green = moderate effect (|d| 0.4–0.9).

Together, the absence of overlap between significant miRNAs in CB1 (+/+) animals compared to CB1 (-/-) animals across all three ligands demonstrates that the identified plasma miRNA signatures are CB1 receptor dependent rather than off-target drug effects. The absence of ligand-induced miRNA changes in CB1-KO mice demonstrates CB1-dependency.

### Distinct CB1-dependent miRNA signatures across CB1 ligands

In general, CB1-dependent miRNA signatures are largely distinct across the three CB1 ligands, suggesting that each ligand elicits a unique miRNA response. As shown in a Venn diagram, none of the differentially regulated CB1-dependent miRNAs in CB1(+/+) mice were shared across all three ligands (Fig. 4). However, one miRNA, mmu-let-7c-5p, was shared between THC and CP55,940, but was absent from ZCZ011 CB1 dependent miRNA set. The effect sizes for THC-regulated CB1-dependent miRNAs ranged from |Cohen’s d| = 0.85 to 1.55, indicating moderate to large effects across six miRNAs (Table 1). CP55,940 produced the largest number of CB1-dependent miRNA expressions, comprising 12 miRNAs with effect sizes ranging from |Cohen’s d| = 0.86 to 1.81 (Table 2). ZCZ011 produced eight CB1 receptor-dependent miRNAs with effect sizes ranging from |Cohen’s d| = 0.86 to 2.69, which reflected the largest individual effect sizes observed across all three ligands (Table 3).

**Figure 4.**
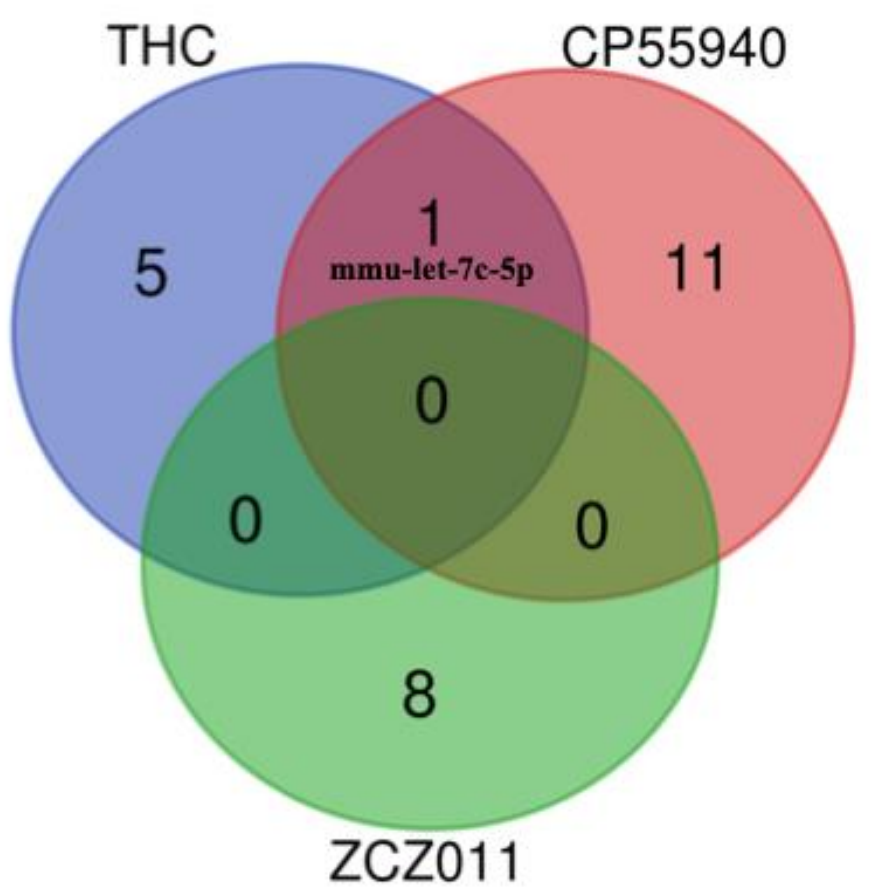
Venn diagram of CB1-dependent plasma miRNAs identified across three CB1 ligands. The Venn diagram shows overlap among CB1-dependent plasma miRNAs significantly regulated following THC, CP55,940, and ZCZ011 treatment in CB1 wild-type (+/+) mice. THC, CP55,940, and ZCZ011 produced 6, 12, and 8 CB1-dependent miRNAs, respectively. mmu-let-7c-5p was the only CB1-dependent miRNA shared between THC and CP55,940. No CB1-dependent miRNAs were shared between ZCZ011 and either orthosteric agonist, and no miRNAs were common to all three ligands.

### Directionality of CB1-dependent miRNA regulation differs across ligands

The direction of CB1 receptor-dependent miRNA regulation diverged across the three ligands (Fig. 5). THC produced a predominantly upregulated profile, with 5 of 6 miRNAs upregulated (|Cohen’s d| = 0.855–1.548) and 1 downregulated (|Cohen’s d| = 1.068). CP55,940 produced a predominantly downregulated profile, with 11 of 12 miRNAs downregulated (|Cohen’s d| = 0.856–1.806) and 1 upregulated (|Cohen’s d| = 1.114). ZCZ011 also produced a predominantly downregulated profile, with 7 of 8 miRNAs downregulated (|Cohen’s d| = 0.858– 2.190) and 1 upregulated (|Cohen’s d| = 2.693), with the largest single effect size observed across the entire dataset (Fig. 5a-c; Tables 1–3). In sum, CP55,940 and ZCZ011 had predominantly downregulated directional profiles, while THC showed the opposite profile.

**Figure 5.**
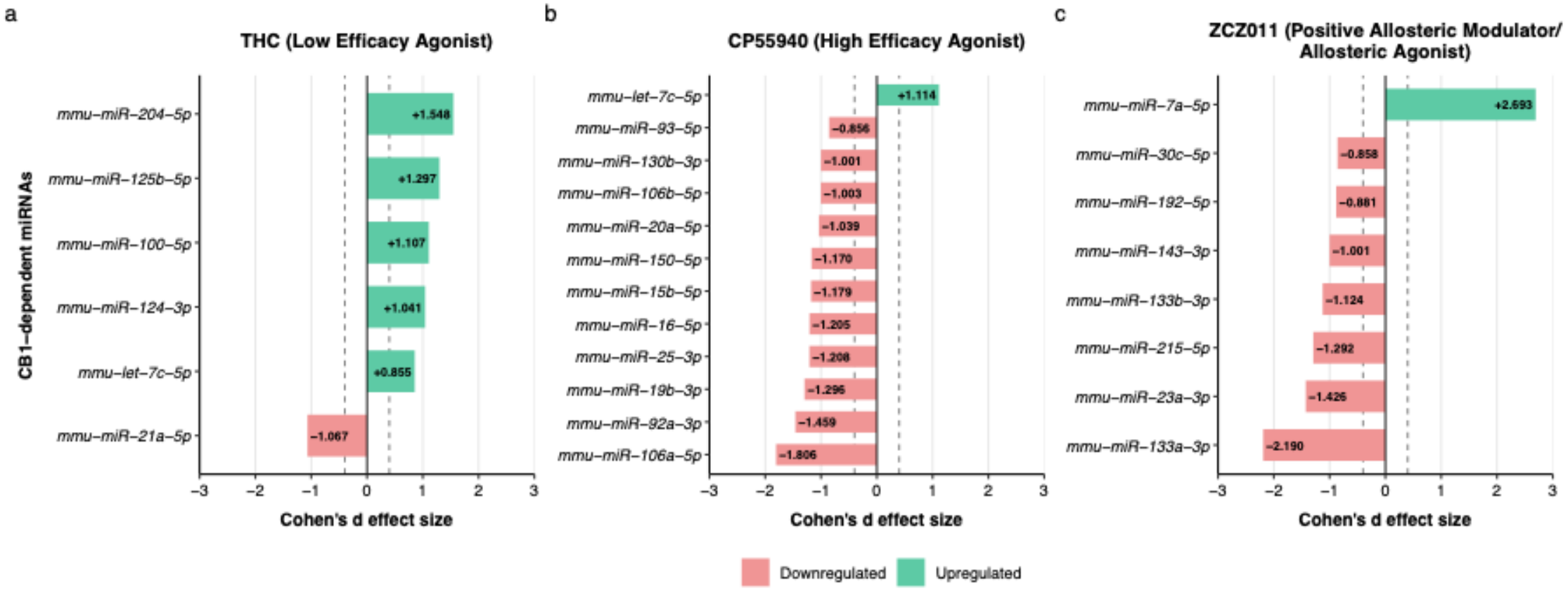
Directionality of CB1-dependent plasma miRNA regulation across three ligands. Cohen’s *d* effect sizes are shown for CB1-dependent plasma miRNAs identified following treatment with (a) THC, (b) CP55,940, and (c) ZCZ011 in CB1 wild-type (+/+) mice relative to their respective vehicle-treated controls. Positive effect sizes indicate upregulation and are shown in green, whereas negative effect sizes indicate downregulation and are shown in red. Vertical dashed lines indicate the effect-size threshold (|*d*| > 0.4), and the solid vertical line represents no change (*d* = 0). Numerical values indicate the Cohen’s *d* effect size for each miRNA.

### Discriminatory performance of CB1-dependent plasma miRNAs

ROC curve analysis of CB1-dependent miRNAs in CB1 (+/+) mice revealed moderate to excellent discriminatory performance across all three ligands (AUC = 0.679–1.000; Table 4). In the THC group, AUC values ranged from 0.714 to 0.898, with mmu-miR-204-5p as the top performer (AUC = 0.898, sensitivity = 85.7%, specificity = 71.4%; Fig. 6a) followed by mmu-miR-21a-5p (AUC = 0.816, sensitivity = 85.7%, specificity = 85.7%; Fig. 6d). In the CP55,940 group, AUC values ranged from 0.679 to 0.893, with mmu-miR-106a-5p achieving the highest discrimination (AUC = 0.893, sensitivity = 57.1%, specificity = 87.5%; Fig. 6b) followed by mmu-miR-150-5p (AUC = 0.839, sensitivity = 71.4%, specificity = 87.5%; Fig. 6e). In the ZCZ011 group, AUC values ranged from 0.734 to 1.000, with mmu-miR-7a-5p achieving perfect classification (AUC = 1.000, sensitivity = 100%, specificity = 100%; Fig. 6c), the highest diagnostic performance observed across the entire dataset, followed by mmu-miR-23a-3p (AUC = 0.953, sensitivity = 87.5%, specificity = 87.5%; Fig. 6f). Complete ROC statistics for all CB1-dependent miRNAs are reported in Table 4 and Supplementary Figure S1.

**Figure 6.**
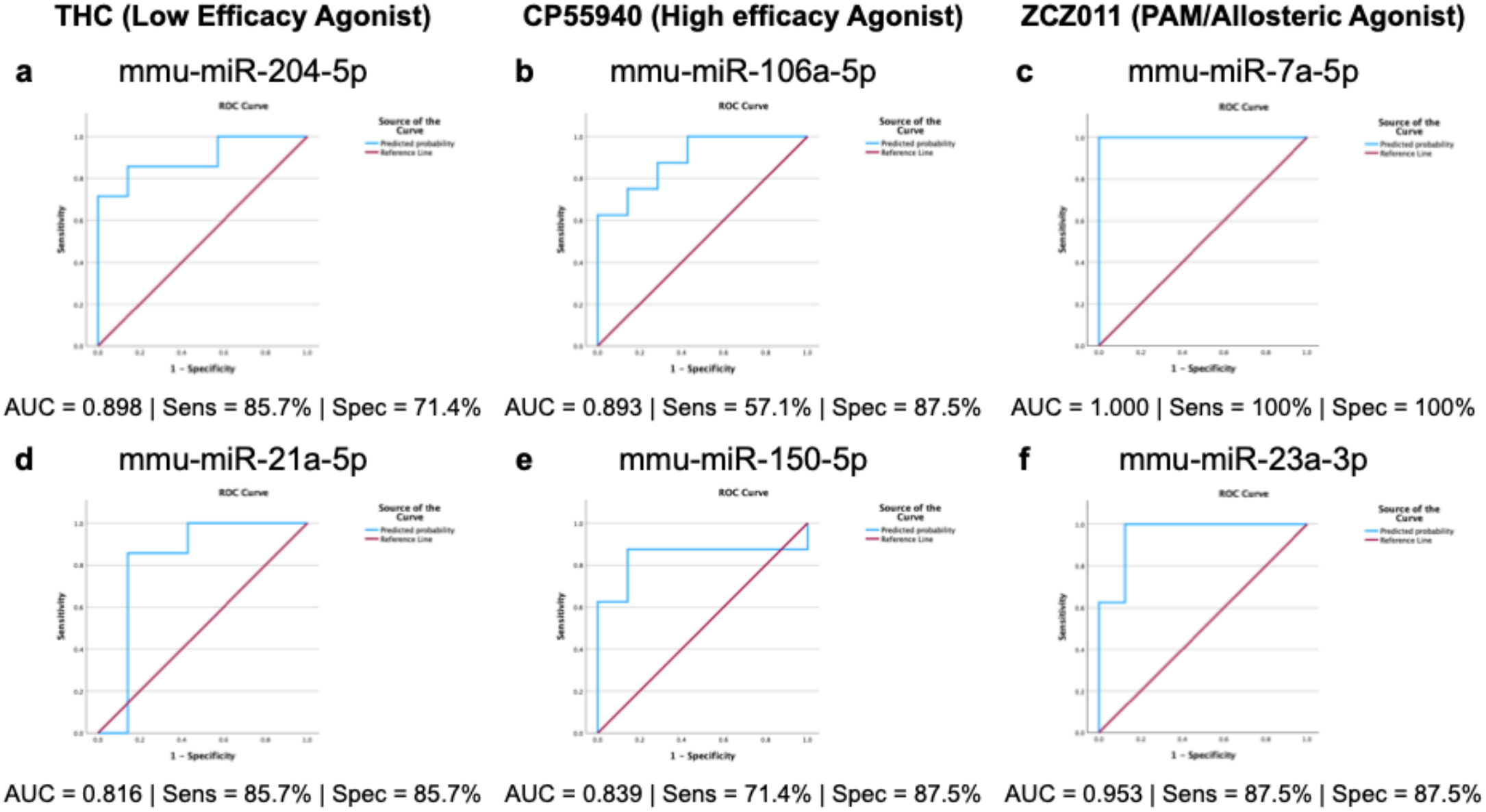
Receiver operating characteristic (ROC) curves. Receiver operating characteristic (ROC) curves for the top-performing CB1-dependent plasma miRNAs following CB1 ligand treatment. ROC curves show the discriminatory performance of selected CB1-dependent plasma miRNAs for distinguishing ligand-treated from vehicle-treated CB1 wild-type (+/+) mice. (a) THC, mmu-miR-204-5p; (b) CP55,940, mmu-miR-106a-5p; (c) ZCZ011, mmu-miR-7a-5p; (d) THC, mmu-miR-21a-5p; (e) CP55,940, mmu-miR-150-5p; and (f) ZCZ011, mmu-miR-23a-3p. The blue line represents the ROC curve and the diagonal red line represents reference performance. Area under the curve (AUC), sensitivity (Sens), and specificity (Spec) values are reported beneath each panel.

**Table 4.** ROC curve analysis of CB1-dependent plasma miRNAs in wild-type mice.

| **Ligand Class** | **CB1 dependent miRNA** | **AUC** | **Sensitivity** | **Specificity** | **Discrimination** |
|---|---|---|---|---|---|
| **THC**<br>Low Efficacy Agonist | **mmu-miR-204-5p\*** | **0.898** | **85.70%** | **71.40%** | **Good** |
|  | **mmu-miR-21a-5p\*** | **0.816** | **85.70%** | **85.70%** | **Good** |
|  | mmu-miR-124-3p | 0.796 | 71.40% | 71.40% | Acceptable |
|  | mmu-miR-125b-5p | 0.796 | 71.40% | 85.70% | Acceptable |
|  | mmu-miR-100-5p | 0.755 | 85.70% | 71.40% | Acceptable |
|  | mmu-let-7c-5p | 0.714 | 71.40% | 57.10% | Acceptable |
| **CP55940**<br>High Efficacy Agonist | **mmu-miR-106a-5p\*** | **0.893** | **57.10%** | **87.50%** | **Good** |
|  | **mmu-miR-150-5p\*** | **0.839** | **71.40%** | **87.50%** | **Good** |
|  | mmu-miR-19b-3p | 0.821 | 71.40% | 87.50% | Good |
|  | mmu-miR-92a-3p | 0.804 | 71.40% | 75% | Good |
|  | mmu-miR-15b-5p | 0.804 | 57.10% | 75% | Good |
|  | mmu-miR-16-5p | 0.804 | 57.10% | 62.10% | Good |
|  | mmu-miR-106b-5p | 0.786 | 71.40% | 75% | Acceptable |
|  | mmu-miR-25-3p | 0.786 | 71.40% | 62.50% | Acceptable |
|  | mmu-miR-20a-5p | 0.768 | 71.40% | 62.50% | Acceptable |
|  | mmu-miR-130b-3p | 0.750 | 71.40% | 50% | Acceptable |
|  | mmu-let-7c-5p | 0.714 | 57.10% | 87.50% | Acceptable |
|  | mmu-miR-93-5p | 0.679 | 42.90% | 50% | Poor |
| **ZCZ011**<br>Positive Allosteric Modulator | **mmu-miR-7a-5p\*** | **1.000** | **100%** | **100%** | **Excellent** |
|  | **mmu-miR-23a-3p\*** | **0.953** | **87.50%** | **87.50%** | **Excellent** |
|  | mmu-miR-133a-3p | 0.938 | 87.50% | 75% | Excellent |
|  | mmu-miR-133b-3p | 0.797 | 75% | 75% | Acceptable |
|  | mmu-miR-143-3p | 0.766 | 75% | 75% | Acceptable |
|  | mmu-miR-215-5p | 0.766 | 62.50% | 87.50% | Acceptable |
|  | mmu-miR-30c-5p | 0.766 | 50% | 62.50% | Acceptable |
|  | mmu-miR-192-5p | 0.734 | 62.50% | 62.50% | Acceptable |

Note: The top two-performing miRNAs within each ligand are shown in bold and asterisked (\*) . AUC values were interpreted as follows: >0.9, excellent discrimination; 0.8–0.9, good discrimination; 0.7–0.8, acceptable discrimination; 0.6–0.7, poor discrimination; and 0.5, no discrimination. Sensitivity and specificity values ≥70% were considered indicative of acceptable discriminatory performance. miRNAs are ordered by descending AUC within each ligand. Color coding indicates discrimination category: dark green = excellent, medium green = good, light green = acceptable, and pale green = poor discrimination. AUC, area under the receiver operating characteristic curve.

### Predicted pathway enrichment of CB1-dependent miRNA signatures

KEGG pathway enrichment analysis (DIANA-miRPath v3.0, microT-CDS, FDR-corrected) performed separately for CB1-dependent upregulated and downregulated miRNA sets revealed ligand-associated pathway signatures with convergence restricted to the orthosteric ligands (Fig. 7; Table 5). CP55490 was associated with a greater number of predicted enriched pathways (34) than THC (21), whereas ZCZ011 exposure resulted in predicted enrichment of only six pathways. Mucin type O-glycan biosynthesis was the only pathway enriched across all three ligands, driven by distinct miRNAs in each group, indicating independent convergence rather than a shared mechanism. Three pathways (i.e., extracellular matrix (ECM)-receptor interaction, fatty acid degradation, and amoebiasis) were uniquely enriched in the upregulated miRNA sets for both THC and CP55,940, with mmu-let-7c-5p contributing to all three pathways of these orthosteric agonists (Fig. 7b; Table 5). These findings identify mmu-let-7c-5p as a potential shared molecular marker of orthosteric CB1 receptor engagement. The estrogen signaling pathway was shared between THC- and ZCZ011-upregulated miRNA sets, though pathway enrichment was driven by distinct, non-overlapping sets of miRNAs in each group. In contrast, for CP55,940 exposure, the estrogen signaling pathway enrichment was associated with a set of downregulated miRNAs. Four pathways (i.e., Hippo signaling, Cytokine-cytokine receptor interaction, MAPK signaling, and Proteoglycans in cancer) were shared between THC and CP55,940 downregulated miRNA sets but driven by a single miRNA in THC (mmu-miR-21a-5p) versus multiple miR-106/20/93 family members in CP55,940. These findings indicate convergent pathway enrichment through distinct post-transcriptional mechanisms. Four CP55,940 pathways (i.e., ECM-receptor interaction, MAPK signaling, PI3K-Akt signaling, and Signaling pathways regulating pluripotency of stem cells) appeared simultaneously in both upregulated and downregulated miRNA-associated sets (Fig. 7b; Table 5). These findings reflect competing regulatory influences of opposing CB1-dependent miRNAs on shared pathway targets All four pathways enriched by downregulated ZCZ011 miRNAs were absent from both orthosteric ligands, suggesting that positive agonist allosteric CB1 modulation produces a qualitatively distinct systems-level pathway signature.

**Figure 7.**
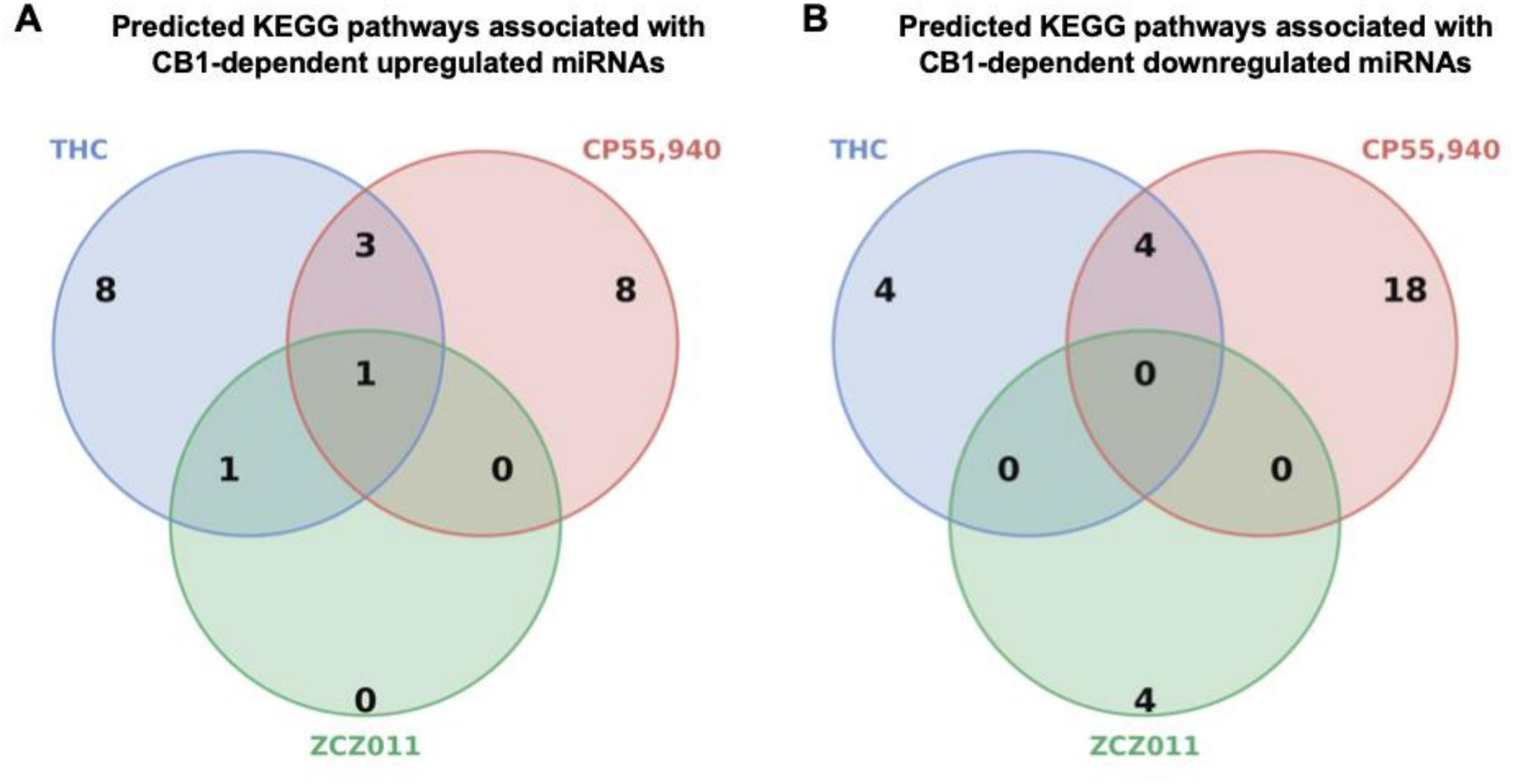
Venn diagram of KEGG pathways predicted by CB1-dependent upregulated and downregulated miRNAs across three ligands. Figure 7a. Venn diagram of KEGG pathways predicted from CB1-dependent upregulated miRNAs across three ligands. The Venn diagram shows overlap among KEGG pathways identified from predicted targets of CB1-dependent upregulated miRNAs following THC, CP55,940, and ZCZ011 treatment. Numbers indicate the number of predicted pathways unique to each ligand or shared between ligand groups. Figure 7b. Venn diagram of KEGG pathways predicted from CB1-dependent downregulated miRNAs across three ligands. The Venn diagram shows overlap among KEGG pathways identified from predicted targets of CB1-dependent downregulated miRNAs following THC, CP55,940, and ZCZ011 treatment. Numbers indicate the number of predicted pathways unique to each ligand or shared between ligand groups.

**Table 5.** KEGG pathways shared across CB1 ligand classes predicted by CB1-dependent miRNA regulation.

| **Overlap** | **Pathway** | **KEGG ID** | **Ligand class** | **p-value** | **#miRNAs** | **miRNAs** | **miRNA regulation** |
|---|---|---|---|---|---|---|---|
| THC ∩ CP55,940 | ECM-receptor interaction | mmu04512 | THC | <1e-325 | 2 | mmu-miR-124-3p; mmu-let-7c-5p | Upregulated |
| THC ∩ CP55,940 |  | mmu04512 | CP55,940 | < 1e-325 | 1 | mmu-let-7c-5p | Upregulated |
| THC ∩ CP55,940 | Fatty acid degradation | mmu00071 | THC | 3.42E-07 | 2 | mmu-miR-124-3p; mmu-let-7c-5p | Upregulated |
| THC ∩ CP55,940 |  | mmu00071 | CP55,940 | 4.21E-06 | 1 | mmu-let-7c-5p | Upregulated |
| THC ∩ CP55,940 | Amoebiasis | mmu05146 | THC | 2.15E-08 | 2 | mmu-miR-124-3p; mmu-let-7c-5p | Upregulated |
| THC ∩ CP55,940 |  | mmu05146 | CP55,940 | 3.87E-07 | 1 | mmu-let-7c-5p | Upregulated |
| THC ∩ ZCZ011 | Estrogen signaling pathway | mmu04915 | THC | 1.23E-04 | 1 | mmu-miR-204-5p | Upregulated |
| THC ∩ ZCZ011 |  | mmu04915 | ZCZ011 | 4.44E-02 | 1 | mmu-miR-7a-5p | Upregulated |
| THC ∩ CP55,940 ∩ ZCZ011 | Mucin type O-Glycan biosynthesis | mmu00512 | THC | 4.20E-08 | 2 | mmu-miR-125b-5p; mmu-let-7c-5p | Upregulated |
| THC ∩ CP55,940 ∩ ZCZ011 |  | mmu00512 | CP55,940 | 2.12E-07 | 1 | mmu-let-7c-5p | Upregulated |
| THC ∩ CP55,940 ∩ ZCZ011 |  | mmu00512 | ZCZ011 | 2.12E-07 | 1 | mmu-miR-7a-5p | Upregulated |
| THC ∩ CP55,940 | Hippo signaling pathway | mmu04390 | THC | 3.10E-05 | 1 | mmu-miR-21a-5p | Downregulated |
| THC ∩ CP55,940 |  | mmu04390 | CP55,940 | 2.87E-04 | 2 | mmu-miR-20a-5p; mmu-miR-106b-5p | Downregulated |
| THC ∩ CP55,940 | Cytokine-cytokine receptor interaction | mmu04060 | THC | 1.89E-04 | 1 | mmu-miR-21a-5p | Downregulated |
| THC ∩ CP55,940 |  | mmu04060 | CP55,940 | 4.12E-03 | 2 | mmu-miR-20a-5p; mmu-miR-106b-5p | Downregulated |
| THC ∩ CP55,940 | MAPK signaling pathway | mmu04010 | THC | 2.45E-05 | 1 | mmu-miR-21a-5p | Downregulated |
| THC ∩ CP55,940 |  | mmu04010 | CP55,940 | 1.23E-04 | 4 | mmu-miR-106a-5p; mmu-miR-20a-5p; mmu-miR-106b-5p; mmu-miR-93-5p | Downregulated |
| THC ∩ CP55,940 | Proteoglycans in cancer | mmu05205 | THC | 4.67E-04 | 1 | mmu-miR-21a-5p | Downregulated |
| THC ∩ CP55,940 |  | mmu05205 | CP55,940 | 3.54E-03 | 2 | mmu-miR-92a-3p; mmu-miR-19b-3p | Downregulated |

Note: Shared pathways were identified by KEGG enrichment analysis of predicted targets of CB1-dependent miRNAs following THC, CP55,940, and ZCZ011 treatment. The column titled ‘Overlap’ depicts ligand combinations in which each pathway was identified. The columns titled ‘#miRNAs’ and ‘miRNAs’ depicts the number and identity of CB1-dependent miRNAs associated with each pathway. Column titled ‘miRNA regulation’ refers to the direction of regulation of the associated miRNAs, not activation or inhibition of the pathway.

## DISCUSSION

The present study provides supporting evidence that circulating plasma miRNAs serve as a noninvasive measure for identifying CB1-dependent pharmacodynamic biomarkers that distinguish among different CB1 receptor ligands. We determined the circulating miRNA expression profiles of the orthosteric CB1 agonists THC and CP55,940 as well as the CB1 PAM/allosteric agonist ZCZ011. Through the use of CB1 (+/+) and CB1 (-/-) mice, we discovered that each ligand elicited a distinct pattern of CB1-dependent miRNA expression. Specifically, THC, CP55,940, and ZCZ011 were associated with 6, 12, and 8 CB1-dependent miRNAs, respectively. Notably, only a single CB1-dependent miRNA was shared between the two orthosteric agonists, highlighting the limited overlap among the circulating miRNA signatures. In addition, the absence of significant differences among the vehicle control groups across the three experiments suggests that other factors did not significantly influence the multivariate miRNA expression profile.

This study also revealed miRNAs specific to CB1 (-/-) mice. Specifically, THC and ZCZ011 produced four significantly regulated miRNAs in CB1 (-/-) mice that were not observed in their respective CB1 (+/+) miRNA signatures. However, CP55,940 was not associated with any miRNAs that were specific to CB1 (-/-) mice. The expression of the miRNAs in CB1 (-/-) mice may reflect compensatory adaptations associated with CB1 deletion throughout development, genotype-dependent drug responses, or other unresolved biological mechanisms. Together, these findings demonstrate the utility of using CB1(+/+) and CB1 (-/-) mice to identify CB1 dependent regulation of miRNAs.

Among the CB1-dependent miRNAs, mmu-let-7c-5p was the only common upregulated miRNA in THC- and CP55940-treated mice but was absent from the ZCZ011 signature. This selective overlap suggests that mmu-let-7c-5p may be associated with responses to orthosteric CB1 agonists examined in this study. CB1-dependent regulation has previously been demonstrated for another member of the let-7 family, let-7d, with CB1 activation increasing let-7d expression and CB1 blockade or loss reducing its expression in neuronal cells [40]. Let-7c has been shown to regulate neuronal morphology, synaptic function, and neuronal excitability in human neurons [41]. Beyond its neuronal functions, let-7c/let-7c-5p has also been implicated in immune and inflammatory regulation. In macrophages, let-7c regulates polarization and promotes an M2-like phenotype, in part through direct targeting of C/EBP-δ [42]. In a mouse model of traumatic brain injury, let-7c-5p attenuated neuroinflammation and modulated microglia/macrophage activation [43]. Circulating let-7c-5p has also been detected in plasma extracellular vesicles and investigated as a candidate biomarker in vascular and inflammatory conditions, including stable coronary artery disease and acute chest syndrome in sickle cell disease [44]. Together, these findings provide broader biological context for the CB1-dependent let-7c-5p regulation appear to be tissue and context-dependent, and changes in plasma do not necessarily reflect its regulation or functional role within individual tissues. Therefore, additional orthosteric CB1 agonists and allosteric ligands will need to be assessed to determine whether mmu-let-7c-5p is consistently and specifically associated with orthosteric CB1 engagement.

The CB1 receptor-dependent miRNA signatures differed markedly in directionality across the tested ligands. THC generated a predominantly upregulated profile (i.e., increases in five of six CB1-dependent miRNAs), whereas CP55,940 generated a predominantly downregulated profile (i.e., decreases in 11 of 12 CB1-dependent miRNAs). Notably, THC and CP55,940 produced these divergent patterns despite both acting as orthosteric CB1 agonists, indicating that engagement of the same receptor binding site does not necessarily result in a uniform circulating miRNA response. ZCZ011 produced a predominantly downregulated profile, with seven of eight CB1-dependent miRNAs decreased. The similar overall directionality of CP55,940 and ZCZ011, despite their different modes of CB1 engagement, further suggests that binding modality alone does not determine the direction of circulating miRNA regulation. Together, these findings suggest that the directionality of CB1-dependent miRNA responses may be influenced by multiple ligand-specific pharmacological properties, including intrinsic efficacy, receptor conformational effects, and downstream signaling. Whether ligand-dependent signaling bias contributes to these divergent miRNA signatures will require direct assessment of G-protein- and β-arrestin-mediated signaling.

ROC curve analysis supported the discriminatory potential of CB1-dependent plasma miRNAs as pharmacodynamic biomarkers. Individual miRNAs showed moderate to excellent performance across the three compounds, with the strongest candidates including mmu-miR-204-5p for THC, mmu-miR-106a-5p for CP55,940, and mmu-miR-7a-5p for ZCZ011. These findings support further evaluation of circulating miRNAs as pharmacodynamic markers of CB1 ligand exposure. However, additional CB1-targeting ligands, dose ranges, and independent cohorts will be needed to determine the reproducibility and pharmacological specificity of these signatures.

Pathway enrichment analysis provided additional biological context for the distinct CB1-dependent miRNA signatures. Despite limited overlap among individual miRNAs, the predicted targets of these miRNAs showed partial convergence on common biological pathways. For instance, mucin-type O-glycan biosynthesis was represented in the upregulated miRNA-associated pathway profiles of THC, CP55,940, and ZCZ011, although the contributing miRNAs differed among ligands. THC and CP55,940 also shared several predicted pathways, including Hippo, MAPK, cytokine-cytokine receptor interaction, ECM, and proteoglycans in cancer, despite these associations being driven by different miRNA repertoires. These findings suggest that distinct ligand associated miRNA responses may partially converge onto overlapping biological processes through different post transcriptional patterns. Estrogen signaling further illustrates this pattern, as it was represented across all three ligand-associated pathway profiles but through different miRNAs and directions of miRNA regulation. THC and ZCZ011 were associated with estrogen signaling through upregulated miRNAs, whereas CP55,940 was associated with the same pathway through several downregulated miRNAs. Together, these results indicate molecular divergence at the individual miRNA level with partial convergence at the predicted pathway level. However, because these pathway associations are on computationally predicted miRNA-target relationships, further experimental investigation is needed to identify biological relevance of these predicted pathways across different CB1 ligands. Collectively, these findings suggest that distinct CB1 ligands produce differentiated circulating miRNA signatures with potential pharmacodynamic relevance, while showing partial convergence at the predicted biological pathway level.

The present study has several limitations that should be considered when interpreting these findings. In particular, the plasma miRNA signatures need to be validated across mammalian model species and assessed for dose-dependency, influences of age and temporal stability before they can be established as pharmacodynamic biomarkers of CB1 receptor engagement. The current study assessed miRNA signatures of CB1 receptor engagement at only one time point, with a single dose of each drug, and an age range of 8 to 28 weeks. This wide age range may induce biological variability in circulating miRNAs and further studies should use narrowly defined age group or explicitly evaluate age as a biological variable. Moreover, conservation of these signatures in human populations remains to be ascertained. For example, therapeutic or recreational usage of cannabinoid-based drugs may be expected to entail repeated exposure to a ligand over a prolonged period. The cumulative impact of multiple exposures needs to be assessed. In this study only two ligand classes were studied, orthosteric agonists with low and high efficacy, and a PAM/allosteric agonist. Thus, future studies including additional ligand classes as well as broader efficacy range within each class will be necessary to determine whether these plasma miRNA signatures represent broader ligand class-specific pharmacodynamic profiles. In addition, the tissue and cellular origins of the circulatory miRNAs remain unknown, limiting the biological pathways and organ systems contributing to these responses. Finally, pathway enrichment analyses were based on computational predictions of miRNA targets and require experimental validation of downstream molecular pathways.

## CONCLUSION

Using CB1 (+/+) and (-/-) mice, this study demonstrates that pharmacologically distinct CB1 ligands produce largely unique CB1-dependent circulating plasma miRNA signatures. These signatures differed in both miRNA composition and directionality, while pathway enrichment analysis revealed partial convergence on overlapping predicted biological pathways. ROC curve analysis further identified individual CB1-dependent plasma miRNAs with moderate to excellent discriminatory performance between ligand- and vehicle-treated mice, supporting their potential utility as minimally invasive pharmacodynamic biomarkers. Collectively these findings provide proof of principle that circulating plasma miRNAs may reflect distinct CB1 associated pharmacodynamic responses and support further evaluation of these signatures across additional ligands, doses, timepoints, and translational models.

## Grant Acknowledgement

This research was supported by UG3NS128439 (DL, DS), by the Joseph H. Shelton foundation (RCM), The Central Virginia Center on Drug Addiction Research (P30DA033934), T32DA007027, VCU School of Medicine.

## Declaration of generative AI and AI-assisted technologies

The AI tool ‘Claude’ was used to refine language.

