## Supplementary Figures for "Plasma miRNAs Biomarkers of CNR1 Occupancy by CB1 Receptor Orthosteric Agonists and a Positive Allosteric Modulator in Mice"

**Author Address:**
1. Texas A&M University, Vashisht College of Medicine, 8447 MREB1, John Sharp Parkway, Bryan, TX 77807
2. Virginia Commonwealth University School of Medicine, Department of Pharmacology and Toxicology, Richmond VA 23298
3. Texas A&M University, Rangel College of Pharmacy, Department of Pharmaceutical Sciences, Kingsville, TX 78363
4. Texas A&M University, College of Dentistry, Department of Biomedical Sciences, Dallas, Texas 75246

Department of Pharmacology and Toxicology, University of Toronto, Toronto, Canada

* Present address: Department of Psychiatry, Columbia University Irving Medical Center, New York State Psychiatric Institute, New York, NY, USA

**Supplementary Figure 1 (a–t). Receiver operating characteristic (ROC) curves for selected CB1-dependent plasma miRNAs following treatment with different CB1 ligand classes.**

ROC curves illustrate the discriminatory performance of individual plasma miRNAs in distinguishing ligand-treated from vehicle-treated wild-type (WT) mice following administration of THC (a–d), CP55,940 (e–n), and ZCZ011 (o–t).

The blue line represents the ROC curve, and the diagonal red line represents chance-level discrimination (AUC = 0.5). The area under the curve (AUC), sensitivity, and specificity are reported beneath each panel.

Abbreviations: AUC, area under the curve; CB1, cannabinoid type 1 receptor; miRNA, microRNA; PAM, positive allosteric modulator; ROC, receiver operating characteristic; THC, $\Delta^9$-tetrahydrocannabinol; WT, wild type.

Supplementary Figure 1. Receiver operating characteristic (ROC) curves for CB1-dependent plasma miRNAs in each ligand class.

#### THC (Partial Agonist)

**(a) mmu-miR-125b-5p**

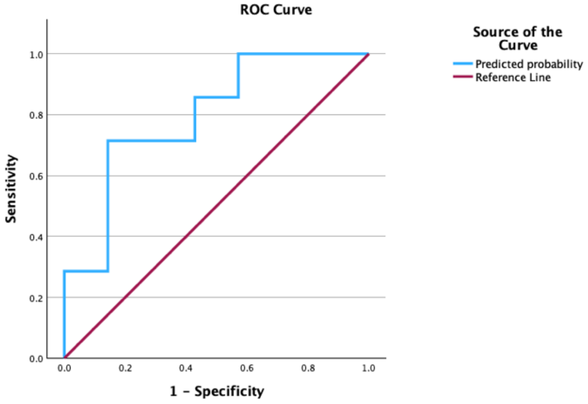


**AUC 0.796 Sensitivity 71.4% Specificity 85.7%**

#### THC (Partial Agonist)

**(b) mmu-miR-124-3p**

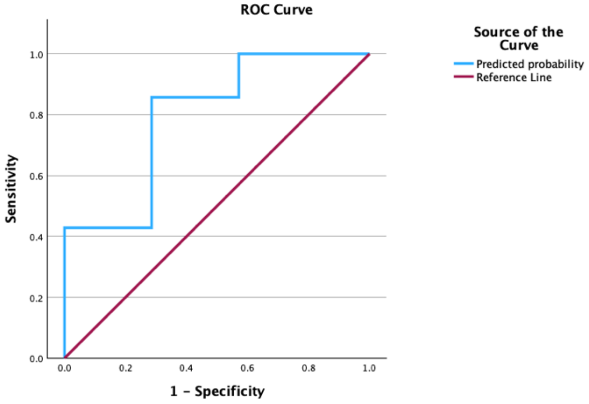


**AUC 0.796 Sensitivity 71.4% Specificity 71.4%**

#### THC (Partial Agonist)

**(c) mmu-miR-100-5p**

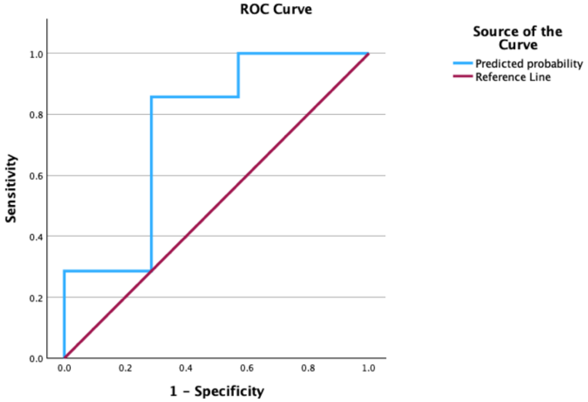


**AUC 0.755 Sensitivity 85.7% Specificity 71.4%**

#### THC (Partial Agonist)

**(d) mmu-let-7c-5p**

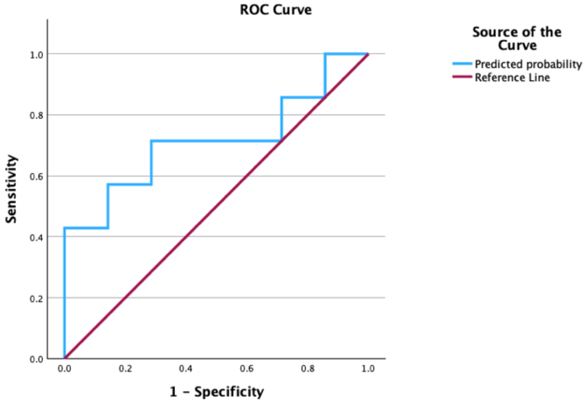


**AUC 0.796 Sensitivity 71.4% Specificity 57.1%**

#### CP55940 (Full Agonist)

**(e) mmu-miR-19b-3p**

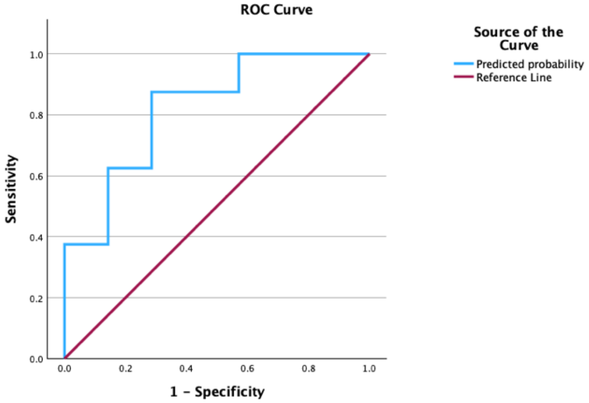


**AUC 0.821 Sensitivity 71.4% Specificity 87.5%**

#### CP55940 (Full Agonist)

**(f) mmu-miR-92a-3p**

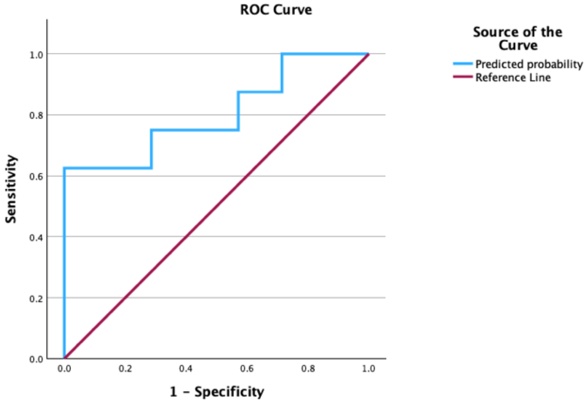


**AUC 0.804 Sensitivity 71.4% Specificity 75%**

### CP55940 (Full Agonist)

#### (g) mmu-miR-15b-5p

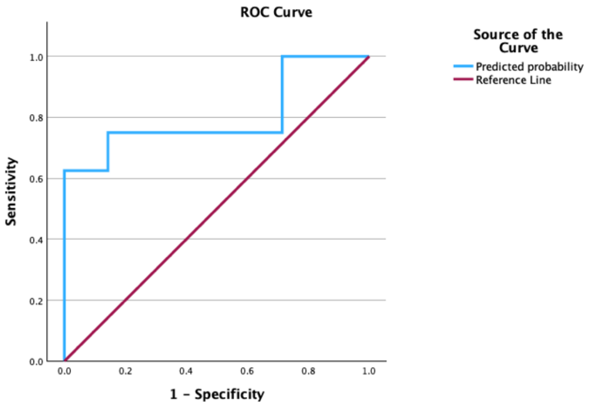


**AUC 0.804 Sensitivity 75% Specificity 57.10%**

### CP55940 (Full Agonist)

#### (h) mmu-miR-16-5p

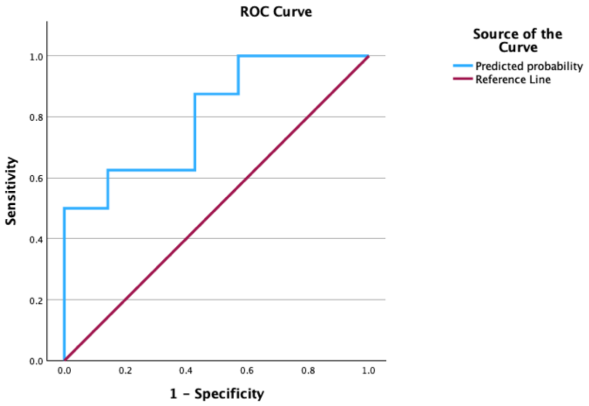


**AUC 0.804 Sensitivity 62.1% Specificity 57.10%**

### CP55940 (Full Agonist)

#### (i) mmu-miR-106b-5p

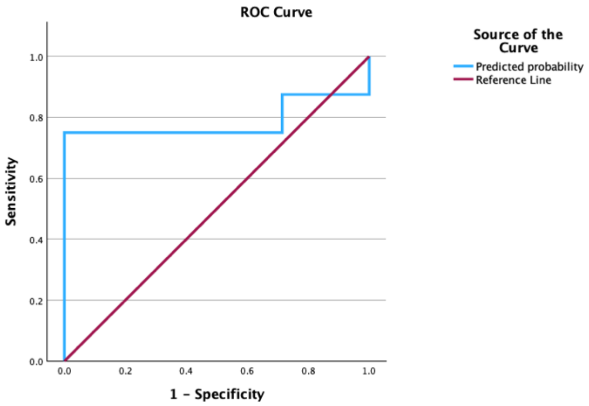


**AUC 0.786 Sensitivity 71.40% Specificity 75%**

### CP55940 (Full Agonist)

#### (j) mmu-miR-25-3p

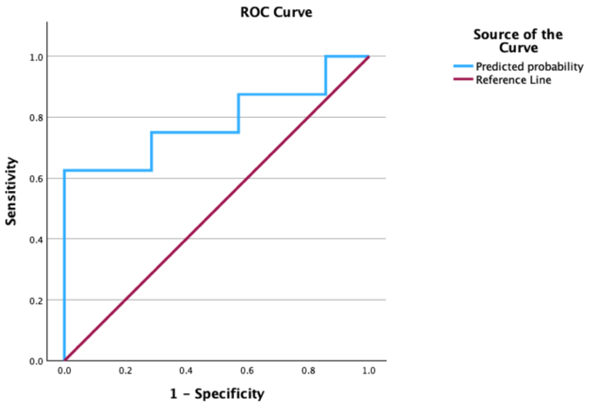


**AUC 0.768 Sensitivity 71.4% Specificity 62.5%**

### CP55940 (Full Agonist)

#### (k) mmu-miR-20a-5p

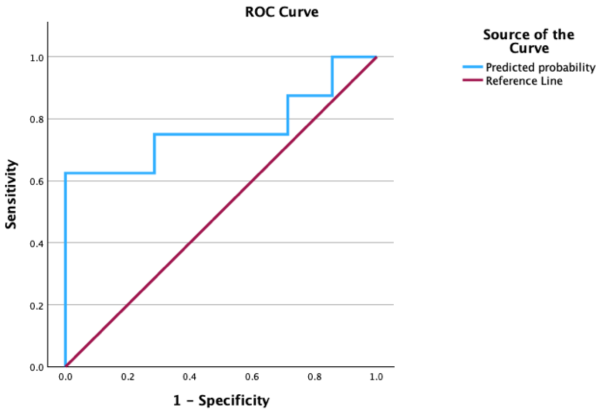


**AUC 0.768 Sensitivity 71.4% Specificity 62.5%**

### CP55940 (Full Agonist)

#### (l) mmu-miR-130b-3p

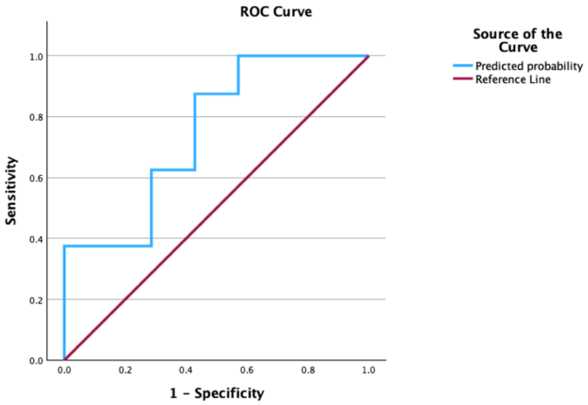


**AUC 0.75 Sensitivity 50% Specificity 71.40%**

#### CP55940 (Full Agonist)

##### (m) mmu-let-7c-5p

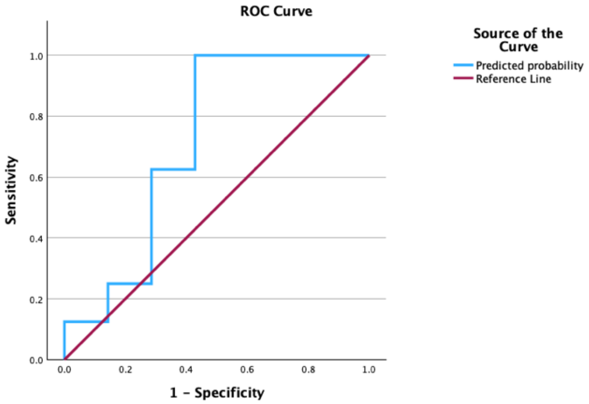


**AUC 0.714 Sensitivity 87.5% Specificity 57.10%**

#### CP55940 (Full Agonist)

##### (n) mmu-miR-93-5p

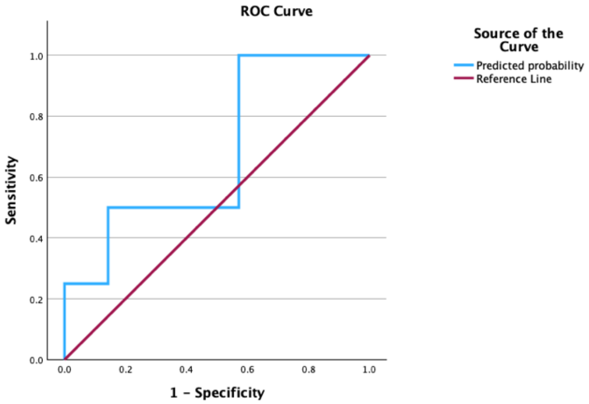


**AUC 0.679 Sensitivity 42.9% Specificity 50%**

#### ZCZ011 (PAM)

##### (o) mmu-miR-133a-3p

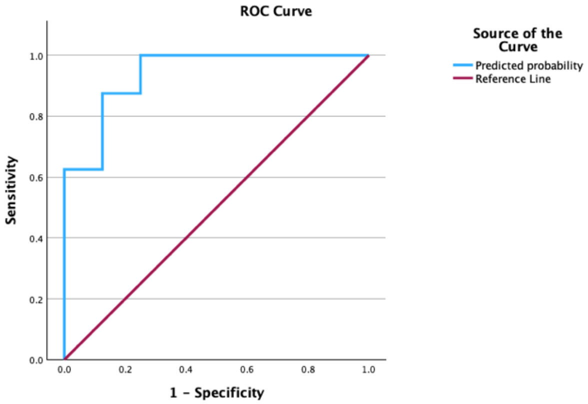


**AUC 0.938 Sensitivity 87.5% Specificity 75%**

#### ZCZ011 (PAM)

##### (p) mmu-miR-133b-3p

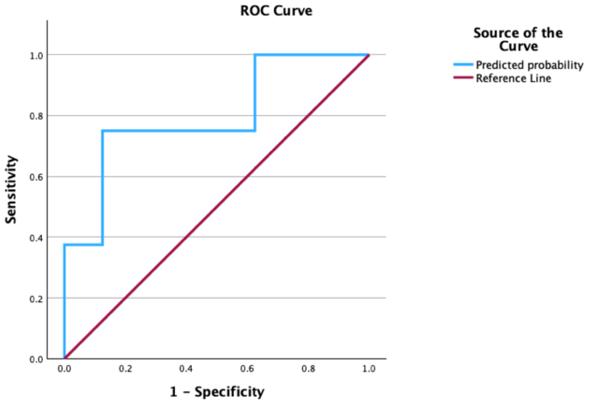


**AUC 0.797 Sensitivity 75% Specificity 75%**

#### ZCZ011 (PAM)

##### (q) mmu-miR-143-3p

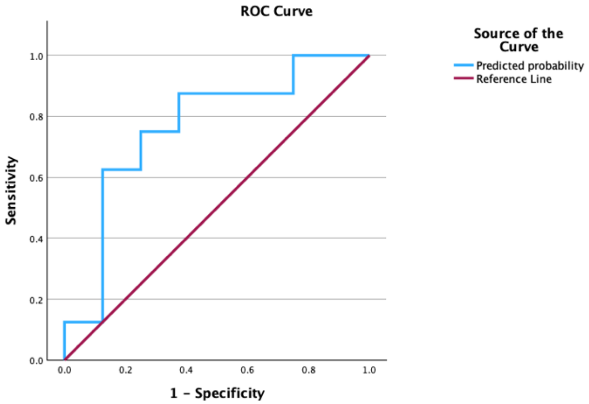


**AUC 0.766 Sensitivity 75% Specificity 75%**

#### ZCZ011 (PAM)

##### (r) mmu-miR-215-5p

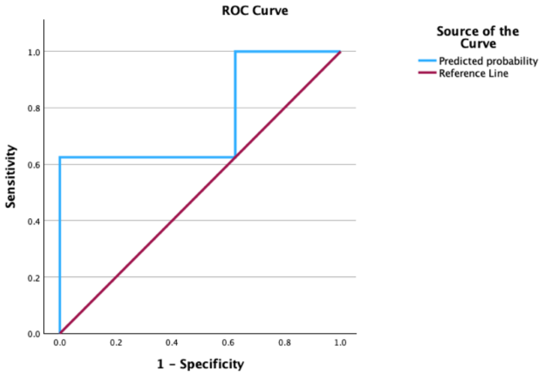


**AUC 0.766 Sensitivity 62.5% Specificity 87.5%**

### ZCZ011 (PAM)

#### (s) mmu-miR-30c-5p

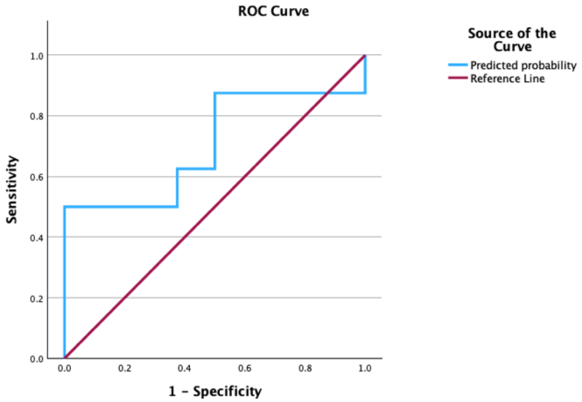


**AUC 0.766 Sensitivity 50.0% Specificity 62.5%**

### ZCZ011 (PAM)

#### (t) mmu-miR-192-5p

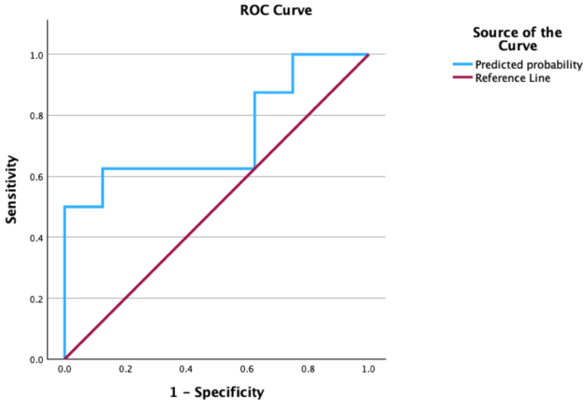


**AUC 0.734 Sensitivity 62.5% Specificity 62.5%**

Note: ROC curves show the discriminatory performance of selected CB1-dependent plasma miRNAs for distinguishing ligand-treated from vehicle-treated CB1 wild-type (+/+) mice. The blue line represents the ROC curve and the diagonal red line represents reference performance. Area under the curve (AUC), sensitivity, and specificity values are reported beneath each panel.
